# Cross-Platform Transcriptomic Reanalysis Reveals Increased Vitamin D Receptor (VDR) Gene Expression in Uterine Leiomyomas Compared with Adjacent Myometrium

**DOI:** 10.64898/2026.12.16.774691

**Authors:** Godfrey Katamba, David Collins Agaba, Mivule A. Kinene, Henry Garvin Mukalazi, Agnes Namaganda, Abdul Musasizi

## Abstract

Uterine leiomyoma is a common benign tumour for which vitamin D is under investigation as an antifibrotic treatment. Whether the vitamin D receptor behaves consistently between leiomyoma and adjacent myometrium at the transcript and protein level has not been settled, because individual studies are too small to resolve it. We reanalysed public gene expression data to test whether vitamin D receptor transcript abundance differs between the two tissues. Fourteen candidate series were identified from public repositories, thirteen were assessed for eligibility, and seven met the inclusion criteria, contributing 150 leiomyoma and 154 myometrium specimens across microarray and RNA sequencing platforms. Effect sizes were expressed as Hedges’ g and combined in a random effects meta-analysis using the DerSimonian-Laird estimator, with Hartung-Knapp adjustment, leave-one-out sensitivity analysis and the I-squared statistic. Vitamin D receptor transcript abundance was higher in leiomyoma than in adjacent myometrium, with a pooled g of 0.88 (95% confidence interval 0.53 to 1.23) and moderate, significant heterogeneity (I-squared 62.6 percent). All seven datasets were positive, a sign concordance unlikely under the null of equal direction. Removing one two-colour series reduced heterogeneity to 10.7 percent. The pooled estimate survived leave-one-out analysis, but the 95 percent prediction interval for a future dataset spanned zero. Two pathway genes differed nominally and neither survived conservative adjustment. The transcript finding runs opposite to protein-level evidence from four studies of 114 women, in which receptor protein was lower in leiomyoma. One published qPCR series of 20 paired samples reported the opposite transcript direction to our own, and we cannot reconcile it from the data available. The transcript-protein divergence falls within the known range of transcript-protein discordance and cannot be resolved across studies. It generates a testable hypothesis, that receptor protein turns over faster in leiomyoma, which requires transcript and protein measured in the same specimens.

## Introduction

Uterine leiomyoma is the most common benign tumour of the female reproductive tract, affecting a majority of women by the age of 50 and representing a leading indication for hysterectomy worldwide [1,2]. Despite that frequency, no pharmacological treatment durably resolves existing tumours, and the molecular understanding of the disease remains incomplete. Leiomyomas are characterised by excessive extracellular matrix deposition, an oestrogen- and progesterone-dependent growth pattern, and a high degree of genetic heterogeneity, with MED12, HMGA2 and FH alterations defining distinct molecular subtypes [1,3].

Vitamin D has attracted sustained interest in this disease for a simple epidemiological reason: deficiency is common, and its prevalence tracks the recognised disparities in leiomyoma incidence [4]. Observational work has repeatedly associated low circulating 25-hydroxyvitamin D with the presence of leiomyomas, including a case-controlled study in Chinese women [5], and laboratory studies have shown that the active metabolite 1,25-dihydroxyvitamin D3 inhibits proliferation and extracellular matrix production in leiomyoma cells [6]. The vitamin D receptor (VDR) is a nuclear receptor expressed in both leiomyoma and myometrium, and it is through this receptor that the pathway is presumed to act.

The link between the epidemiological observation and the receptor-level mechanism runs through tissue expression. If vitamin D availability modifies leiomyoma biology, the abundance of its receptor in the target tissue becomes a central quantity: it determines how responsive that tissue can be, and it is the variable a mechanistic account must specify. Yet a recent scoping review of the vitamin D-VDR axis in uterine leiomyomas found the tissue-level literature to be small, methodologically heterogeneous and inconsistent in the direction of its reported effects [7]. Individual studies rarely exceed a few dozen specimens, they span different populations and platforms, and the assays used differ enough that their results are not directly comparable with one another.

A pooled analysis of the deposited transcriptomic record offers a way past that impasse for the transcript-level question specifically. Public repositories now hold a substantial body of leiomyoma expression data generated for other purposes: epigenomic profiling, MED12 stratification, non-coding RNA discovery and race-ethnicity comparisons among them [3,8–11]. Each series is individually modest, but together they represent a far larger and more geographically diverse sample than any single-centre study, and they are already normalised and deposited in analyzable form.

We therefore asked whether VDR transcript differs between leiomyoma and adjacent myometrium, and how consistent that difference is across independent datasets. We also examined three canonical pathway genes, CYP27B1, which produces the active metabolite; CYP24A1, which inactivates it; and RXRA, the heterodimeric partner required for VDR signalling, to establish whether any observed pattern extends beyond the receptor itself. The aim was to produce a quantitative, reproducible reference estimate from data already in the public domain, and to state plainly what such an estimate can and cannot resolve.

## Methods

### Study design

This was a reanalysis of publicly deposited gene-expression datasets, structured as a random-effects meta-analysis of standardised mean differences. No new specimens were collected and no ethical approval was required, since all data were previously published and publicly available in de-identified form.

### Dataset identification and eligibility

Candidate series were sought in the Gene Expression Omnibus and ArrayExpress by searching for uterine leiomyoma, fibroid and myometrium across expression-profiling platforms, including both microarray and RNA-sequencing submissions. Fourteen candidate series were identified. Each was then verified at the level of deposited data: the expression matrix had to be present and retrievable, the sample annotation had to identify leiomyoma and adjacent myometrium unambiguously, and the platform had to support measurement of the genes of interest.

Thirteen series passed verification. One series was excluded at this stage because no expression matrix had been deposited. Six further series were excluded at eligibility review: one contained no leiomyoma tissue, one reported only non-coding RNA, one was a methylation array without transcript measurement, and three lacked any VDR probe or transcript that passed a detection threshold on that platform. The last exclusion is important, since an effect size computed from a probe below background would describe noise.

Seven series met all criteria and were analysed. They contributed 150 leiomyoma and 154 myometrium samples, were measured on five distinct platforms (two Affymetrix formats, two Agilent formats, and RNA sequencing), were released between 2011 and 2023, and originated in five countries. Five were matched designs in which leiomyoma was compared with adjacent myometrium from the same uterus; two were unpaired. Where a series deposited several specimens per donor alongside a matched myometrium sample, a donor-matched subset was analysed for comparability, and this is flagged in the dataset table.

### Data processing and probe rules

Processed matrices were used as deposited. No re-normalisation, batch correction or cross-platform harmonisation was attempted, and the reason is a property of the design: every effect size is estimated within a single dataset, so platform-specific differences cannot bias any individual estimate. They enter the analysis as between-study heterogeneity instead, which is what the random-effects model is built to accommodate.

Where a platform carried multiple probes for a gene, the probe with the highest mean expression across samples in that dataset was retained, so that the most reliably measured probe contributes. Probes were required to pass the platform’s own detection call in the majority of samples; this criterion is what excluded the three series noted above. Expression values were log2-transformed where they had not been already.

### Effect sizes and pooling

For each dataset, the standardised mean difference between leiomyoma and myometrium was computed as Hedges’ g, with a small-sample bias correction [12]. Standardising within each dataset puts the different platforms on a common scale without ever comparing a sample measured on one platform with a sample measured on another.

Pooling used the DerSimonian-Laird random-effects estimator [13], which does not assume a single common true effect across studies. Heterogeneity was summarised with the I-squared statistic. Because the number of contributing datasets is small, the Hartung-Knapp adjustment was applied alongside the conventional interval [14]; it widens the interval to reflect uncertainty in the estimate of between-study variance, and it is the more conservative of the two when few studies contribute.

Four additional procedures tested robustness. Leave-one-out analysis recomputed the pooled estimate with each dataset omitted in turn, to identify whether any single series determined the result. A prediction interval was computed to describe the range in which the effect size of a future dataset from the same distribution of studies would be expected to fall [15]. A sign test compared the observed direction of effect across datasets against the null of equal probability, requiring no distributional assumption about effect sizes. Finally, heterogeneity was re-examined after omission of any series identified as influential.

### Pathway genes

CYP27B1, CYP24A1 and RXRA were analysed by the identical procedure, applied to whichever datasets carried probes passing the detection criterion for each gene. They serve as an internal comparison: the same estimator, applied to genes with fewer contributing datasets, should be read with correspondingly less confidence, and the analysis makes that expectation explicit.

### Within-leiomyoma comparisons

A descriptive comparison of expression among leiomyoma specimens from the same donor was planned and not carried out. The per-sample matrices required to pair multiple specimens from one donor had not been retained for every series, and a proper treatment would require an explicit model of clustering by donor instead of a descriptive summary. Its absence is recorded here so that no reader infers that such a comparison was performed and found nothing.

### Software and reproducibility

Analyses were performed in Python using pandas, NumPy, SciPy and statsmodels. Every input series is a public accession, and the analysis is fully scripted; the accompanying reproducibility manifest and exported notebook record the code and the package versions used, so that each number reported here can be regenerated from source.

## 3. Results

### Dataset identification and characteristics

Fourteen candidate series were identified across GEO and ArrayExpress. Thirteen passed verification at the level of deposited data, and seven met full eligibility. The six exclusions at eligibility review were itemised in the Methods; three of them concerned platforms on which no VDR probe or transcript cleared the detection threshold, which removed series that could not have contributed a meaningful effect size.

The seven included series contributed 150 leiomyoma and 154 myometrium samples. They span five measurement platforms (two Affymetrix formats, two Agilent formats and RNA sequencing), were released between 2011 and 2023, and originate in five countries. Five are matched designs comparing leiomyoma with adjacent myometrium from the same uterus; two are unpaired. **Figure 1** summarises the screening pathway and **Figure 2** displays the individual and pooled VDR estimates. Dataset characteristics are given in Table 1 and Table 2

**Fig 1.**
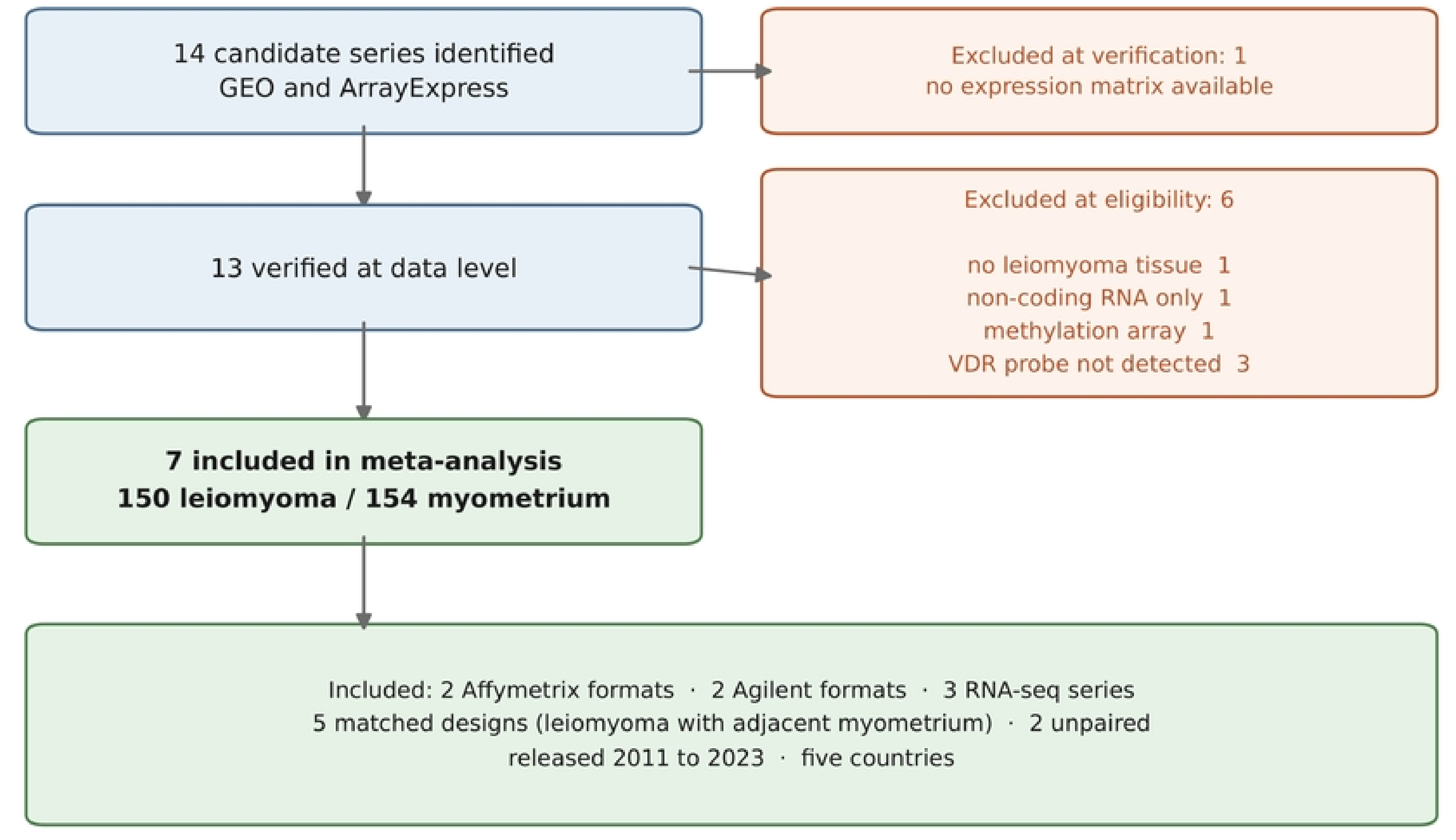
Dataset screening and eligibility. Fourteen candidate series were identified across GEO and ArrayExpress, thirteen verified at the level of deposited data, and seven included in the meta-analysis. Exclusions are itemised with their reasons; three series were excluded because no VDR probe or transcript passed the detection criterion on that platform, so any effect size computed from them would have reflected background signal rather than receptor abundance.

**Fig 2.**
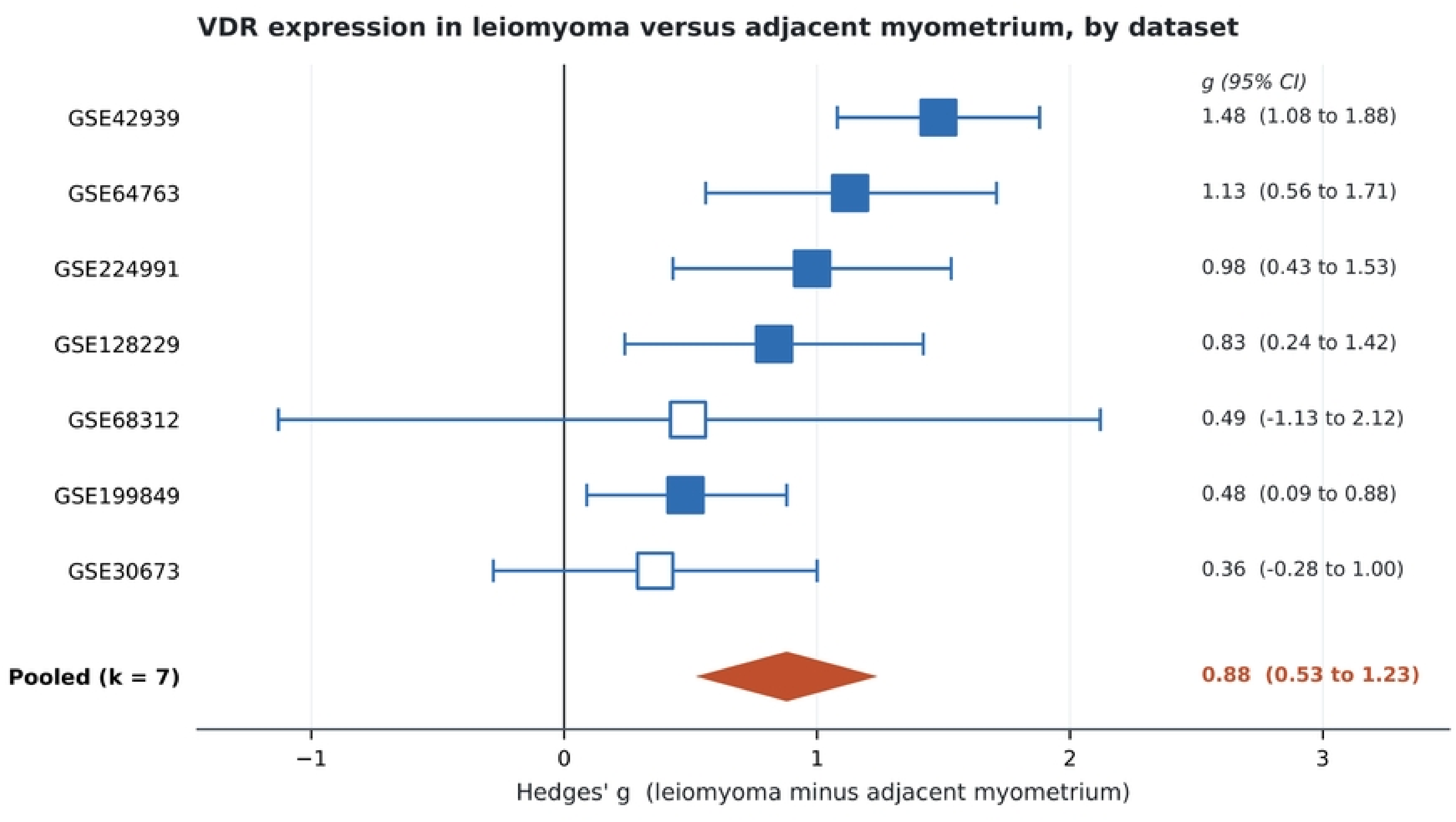
VDR transcript in leiomyoma versus adjacent myometrium. Hedges’ g is shown for each of the seven datasets with its 95% confidence interval; positive values indicate higher expression in leiomyoma. Squares are sized by precision and filled where the interval excludes zero, open where it includes zero. The random-effects pooled estimate is shown as a diamond (g = 0.88, 95% CI 0.53 to 1.23, k = 7). Five of the seven datasets are individually significant; the two that are not (GSE30673 and GSE68312) have wide intervals reflecting small sample size rather than estimates centred on zero.

**Table 1.** Dataset characteristics of the seven included series.

| **Accession** | **Year** | **Country** | **Platform** | **Design** | **Leiomyoma (n)** | **Myometrium (n)** |
|---|---|---|---|---|---|---|
| **GSE64763** | 2015 | USA | Affymetrix U133A | Unpaired | 25 | 29 |
| **GSE42939** | 2012 | Brazil | Agilent two-colour | 51 matched pairs (within-array) | 51 | 51 |
| **GSE224991** | 2023 | USA | RNA-seq | 19 matched pairs | 19 | 19 |
| **GSE128229** | 2020 | USA | RNA-seq | 15 matched pairs | 15 | 15 |
| **GSE30673** | 2011 | Finland | Affymetrix U133 Plus 2.0 | 10 matched pairs | 10 | 10 |
| **GSE68312** | 2017 | Japan / USA | Agilent one-colour | Unpaired | 3 | 3 |
| **GSE199849** | 2022 | UK | RNA-seq | 27 donor-matched pairs (subset) | 27 | 27 |
| **Total** |  | 5 countries | 5 platforms | Mixed paired and unpaired | 150 | 154 |

Sample sizes are those actually analysed, not those deposited: GSE199849 was analysed as a donor-matched subset of its deposited leiomyoma and myometrium specimens. Fourteen candidate series were identified, thirteen verified at the level of deposited data, and seven met eligibility.

**Table 2.**
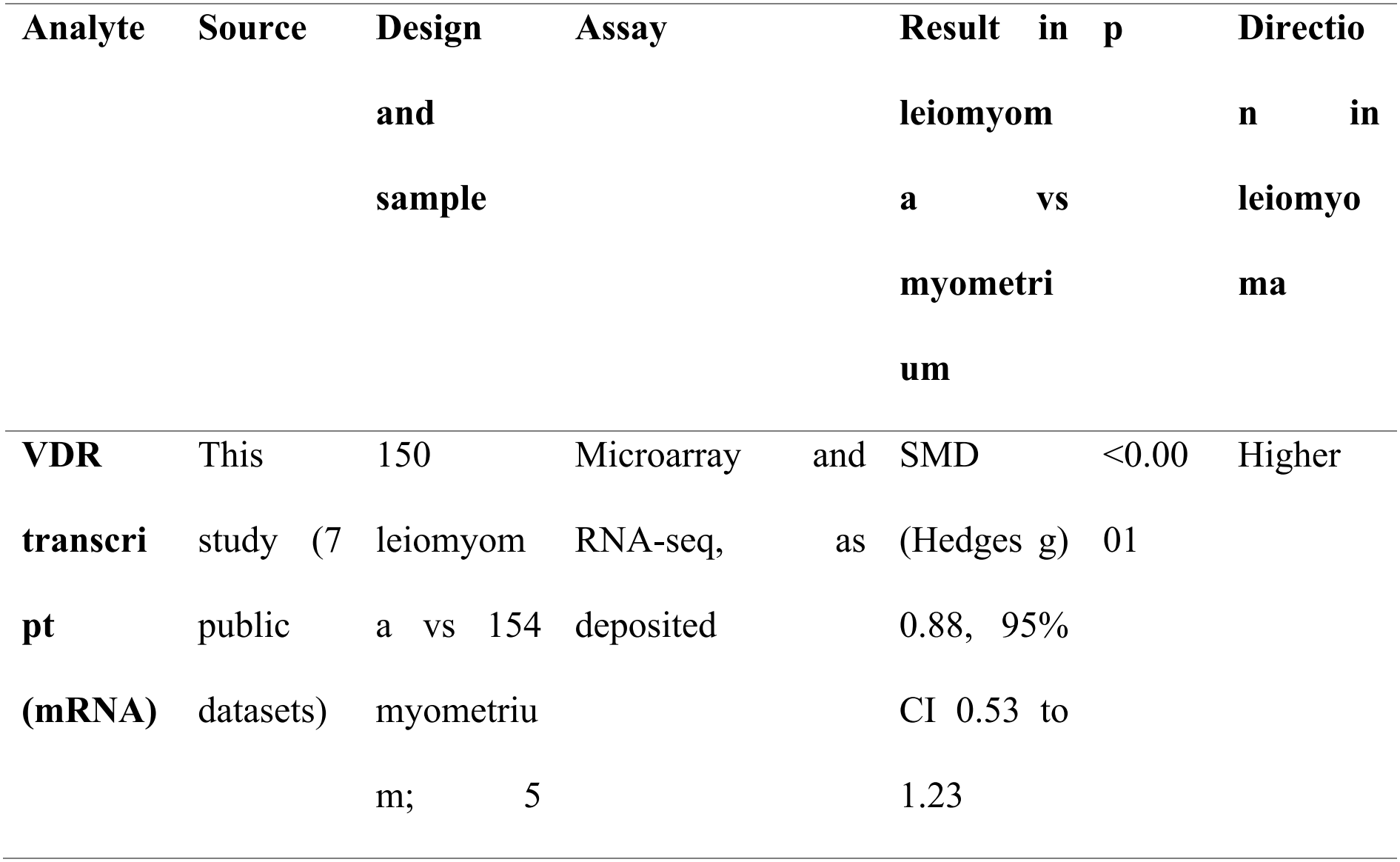
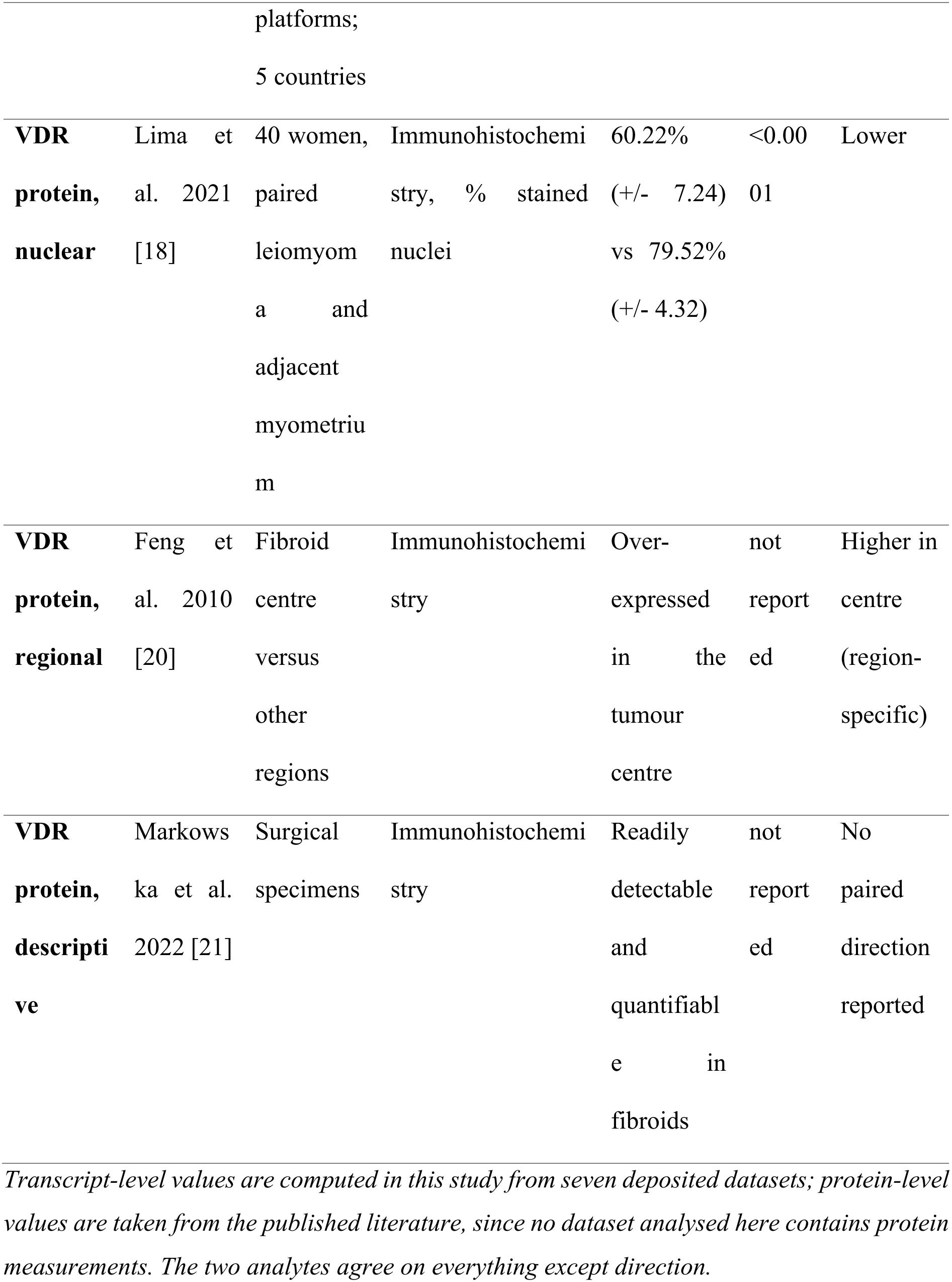
VDR in the same anatomical comparison (leiomyoma versus adjacent myometrium), by analyte.

### Pooled VDR expression

VDR transcript was higher in leiomyoma than in adjacent myometrium in every one of the seven datasets. Per-dataset standardised mean differences were 1.48 (95% CI 1.08 to 1.88) in GSE42939, 1.13 (0.56 to 1.71) in GSE64763, 0.98 (0.43 to 1.53) in GSE224991, 0.83 (0.24 to 1.42) in GSE128229, 0.48 (0.09 to 0.88) in GSE199849, 0.36 (−0.28 to 1.00) in GSE30673 and 0.49 (−1.13 to 2.12) in GSE68312. Five of the seven intervals exclude zero. The two that do not are also the two with the widest intervals, which reflects their small sample sizes; their point estimates lie in the same direction as the rest.

The pooled random-effects estimate was g = 0.88 (95% CI 0.53 to 1.23), with p < 0.0001. Heterogeneity was moderate, at I-squared of 62.6 per cent.

### Heterogeneity and robustness

Leave-one-out analysis produced pooled estimates ranging from 0.73 to 0.98, every one of them significant. The lower bound arose when GSE42939 was omitted; that omission also reduced I-squared from 62.6 to 10.7 per cent, identifying this two-colour Agilent series as the dominant source of between-study inconsistency. With it excluded, the remaining six datasets are close to homogeneous.

The Hartung-Knapp adjustment widened the interval to 0.44 to 1.32 while retaining significance (p = 0.003). A sign test, which assumes nothing about the distribution of effect sizes and uses only their direction, gave p = 0.016 for seven concordant results. The prediction interval, describing where a future dataset from the same distribution of studies would be expected to fall, was -0.16 to 1.92.

The direction of the VDR finding therefore survives four independent robustness procedures. The prediction interval is the one summary of this analysis that admits the possibility of no effect in a future study, and it is reported here on that basis.

### Pathway gene expression

CYP27B1 was nominally higher in leiomyoma, with g = 0.79 (95% CI 0.14 to 1.44, p = 0.018) across four datasets. RXRA was nominally lower, with g = -0.73 (95% CI -1.22 to -0.23, p = 0.004) across five. CYP24A1 showed no clear difference from zero. Heterogeneity for all three genes was high, between 77 and 87 per cent.

Neither of the two nominally significant pathway results retained significance under the Hartung-Knapp adjustment: CYP27B1 gave -0.27 to 1.84 (p = 0.098) and RXRA gave -1.51 to 0.06 (p = 0.063). VDR, analysed by the identical procedure, did retain significance. The contrast is set out in Figure 3, which displays both intervals for each gene.

**Fig 3.**
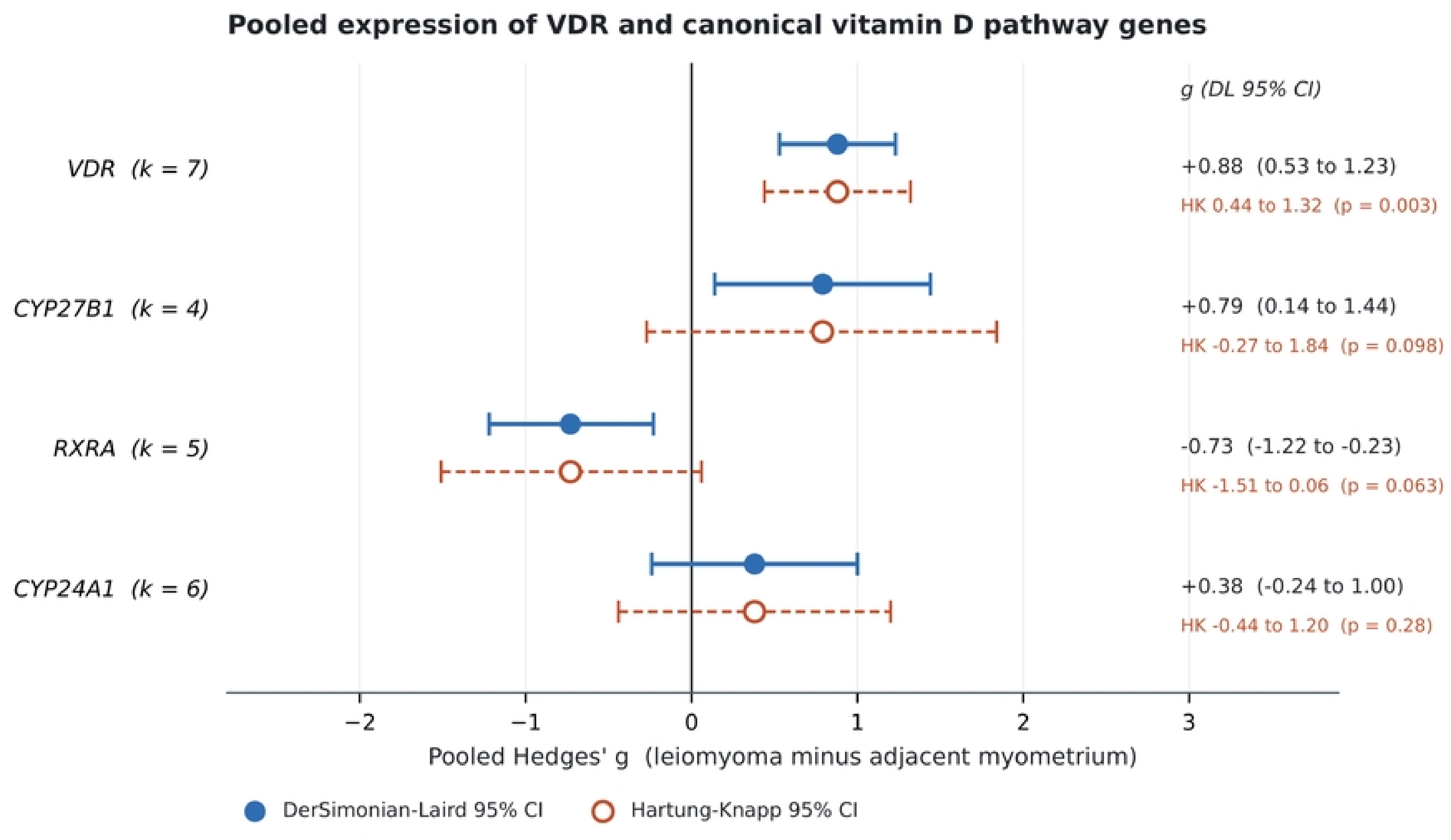
Vitamin D receptor and canonical pathway genes. Pooled Hedges’ g with 95% confidence intervals for VDR and three pathway genes; positive values indicate higher expression in leiomyoma. For each gene the conventional DerSimonian-Laird interval is shown above the null line and the Hartung-Knapp interval below it. VDR is the only gene whose interval remains above zero under both estimators; CYP27B1 and RXRA have nominally significant conventional intervals of comparable width but cross zero under the Hartung-Knapp adjustment, and CYP24A1 shows no difference under either. The number of contributing datasets (k) is given for each gene.

### Within-leiomyoma variation

An exploratory description of expression variation among leiomyoma specimens from the same donor was planned and not performed, for the reasons recorded in the Methods. No result is reported for it, and none is implied.

## Discussion

In this reanalysis of seven public expression datasets, the vitamin D receptor transcript was higher in leiomyoma than in adjacent myometrium, with a pooled Hedges’ g of 0.88 (95% CI 0.53 to 1.23) and consistent direction in every series. The effect was not attributable to any single cohort: leave-one-out estimates ranged from 0.73 to 0.98 and remained above zero throughout, and the two largest paired series contributed independently to the summary. The practical implication is narrow but real. Any future study that proposes to use VDR transcript abundance as a proxy for vitamin D responsiveness in fibroid tissue must first establish that the transcript and the protein move together in the tissue and condition being studied, because the published evidence suggests they do not.

That caution is not particular to leiomyoma. Across nine independent studies in five species, covering 10,792 mRNA-protein pairs, the correlation between transcript and protein abundance ranged from 0.36 to 0.76, with a median of 0.57 [16]. Squaring those coefficients, transcript abundance accounts for roughly 13% to 58% of the variance in protein abundance, typically around a third. A parallel analysis reached the same conclusion by a different route, estimating that mRNA concentration explains approximately 40% of the variation in steady-state protein levels and leaving the remaining 60% to be accounted for by post-transcriptional, translational and degradative regulation [17]. Discordance between a transcript measurement and a protein measurement is therefore the expected case rather than an anomaly, and the direction observed here for VDR is not in itself surprising.

Two qualifications should prevent that observation from being over-read. First, a correlation in the region of 0.57 describes scatter, not inversion. Discordance of this magnitude means transcript abundance is an imperfect predictor of protein abundance; it does not predict that a tissue with more transcript will carry less protein. The literature establishes that the relationship is weak, and identifies the mechanisms capable of decoupling the two, but it does not specify which direction VDR would be displaced in leiomyoma. The correct description of our finding is that it is compatible with, not predicted by, the established decoupling of mRNA and protein abundance. Second, a correlation near 0.57 also allows for genuine divergence between studies and between platforms, which is directly relevant to what follows.

The published protein evidence is more consistent, and more substantial, than a single comparison would suggest. Four independent studies, comprising 114 women in total, report lower VDR protein in leiomyoma than in myometrium: by western blotting in 40 fibroids with adjacent myometrium, in which protein was low in 25 of 40 [citation to be supplied]; by western blotting in 14 patients, in which VDR was lower in 8 of 14 [citation to be supplied]; by qPCR with western blotting in 20 paired samples [19]; and by immunohistochemistry in 40 women, in which VDR-positive nuclei fell from 79.5% in myometrium to 60.2% in leiomyoma [18]. Against this, one immunohistochemical comparison of five women reported VDR to be higher in the centre of the leiomyoma than in the myometrium [20]. The weight of evidence therefore favours reduced VDR protein by a wide margin, but the dissenting observation exists and should be stated rather than omitted.

One published result nevertheless conflicts directly with our own and must be addressed explicitly. The qPCR study cited above [19] reported VDR mRNA to be lower in 15 of 20 paired samples, which is the opposite of the pooled transcript elevation of 0.88 reported here. We do not regard a single series of 20 paired samples as outweighing a pooled estimate drawn from seven datasets and 304 specimens, particularly when all seven of those datasets point in the same positive direction. We are nevertheless unable to reconcile the discrepancy from the data available to us. Candidate explanations include differences in the transcript region queried by qPCR relative to the probes and reads represented in the expression datasets, and cohort-specific factors in a small single-centre series, but the present analysis cannot distinguish between these possibilities and we do not claim to. The appropriate response is to report the conflict plainly and to note that it identifies a specific question, namely whether the direction of the VDR transcript difference varies between populations or between the transcript regions measured, that our design cannot answer.

Among the mechanisms that could produce this pattern, protein turnover is the strongest candidate. Protein half-lives across a proteome span from seconds to days, a range exceeding a thousand-fold, and protein half-life was identified as the single most important biological parameter influencing the mRNA-protein correlation, outweighing translation efficiency, which contributed only about 5% of the variance, and codon usage, which contributed 8.9% [16]. A protein degraded more rapidly in leiomyoma than in myometrium would fall in abundance while its transcript rose or remained unchanged, with no change in transcription required. This yields a specific and testable prediction that the present data cannot address: if VDR protein is subject to faster turnover in leiomyoma, then the discordance should be attenuated by proteasome inhibition, and VDR half-life measured by pulse-chase or by cycloheximide chase should differ between the two tissues. Because the vitamin D receptor is a ligand-regulated protein whose stability is modulated by its ligand, such a mechanism is biologically plausible and does not require a novel regulatory pathway to be invoked. We advance it as a hypothesis for direct testing, not as a conclusion supported by the present data.

The central limitation of this study is its design, and it bears directly on how the discordance should be interpreted. Our estimate of transcript elevation derives from microarray and RNA-sequencing series, while the protein estimates derive from immunohistochemistry and western blotting in different cohorts of women. These are different platforms, different assays, and different patients. A comparative analysis of this kind cannot partition the observed discordance into a biological component and a technical one. The literature does not settle how large the technical component is likely to be. One review treats both biological and methodological constraints as material contributors, noting that analytical variation accounted for 34% to 44% of total variation in the one study that quantified it, while cautioning that this figure cannot be generalised to more accurate mass spectrometry [16]. A second analysis, by contrast, reports replicate correlation coefficients above 0.95 for both transcriptomic and proteomic measurements and concludes that experimental noise is surprisingly low [17]. Given that disagreement, we cannot exclude a technical contribution to the direction observed here, and we do not claim to have demonstrated a biological one.

Several further limitations follow. The component datasets vary in platform, in the proportion of paired versus unpaired specimens, and in clinical annotation, so the pooled estimate summarises a heterogeneous body of evidence rather than a single controlled comparison. Immunohistochemical quantification of a nuclear receptor depends on antibody specificity, on antigen retrieval, and on the scoring convention applied, none of which is standardised across the protein studies we compare against. The protein literature is small, and small studies are disproportionately likely to be published when they report a difference. The presence of at least one study reporting the opposite transcript direction means that our pooled estimate should be read as the dominant tendency across the datasets we could include rather than as a universal finding, and it raises the possibility of publication or selection effects that our qualitative assessment cannot rule out. Finally, the present analysis measured transcript abundance and drew the protein comparison from published reports; it did not measure VDR protein, ligand binding, or downstream transcriptional activity in any specimen.

The experiment that would resolve this is straightforward to specify and has not, to our knowledge, been performed. It requires transcript and protein to be measured in the same specimens, from the same women, with the protein assay calibrated against a standard, with the transcript region harmonised against the probes and reads used in public datasets so that the conflict described above can be attributed, and with VDR half-life determined in parallel so that turnover can be tested as the mechanism rather than inferred as one. Pairing those measurements with a functional readout of vitamin D signalling, such as expression of a validated VDR target gene, would establish whether the transcript difference reported here is translated into a difference in receptor activity. Until such data exist, the appropriate conclusion is a limited one. VDR transcript abundance is reproducibly higher in leiomyoma than in adjacent myometrium across the datasets analysed, the published protein evidence in 114 women points in the opposite direction, and this apparent contradiction falls within the range of transcript-protein behaviour that the literature documents as ordinary while remaining, in this tissue, unexplained.

## Conclusion

The vitamin D receptor transcript is higher in leiomyoma than in adjacent myometrium. Across seven independent public datasets and 304 specimens, the pooled effect was g = 0.88 (95% CI 0.53 to 1.23), every dataset pointed in the same direction, and the estimate survived leave-one-out analysis with the pooled value remaining between 0.73 and 0.98 throughout. This is a reproducible transcript-level observation, and it is the opposite of the direction reported for VDR protein in four studies of leiomyoma tissue.

The contradiction is real but it is not mysterious, and it should not be presented as either. Transcript abundance is an imperfect proxy for protein abundance: across the literature it typically accounts for somewhere between a third and 40% of the variation in steady-state protein levels. What this analysis establishes is that VDR sits at the discordant end of that ordinary distribution in this tissue. What it does not establish is why, because comparing transcript data from one set of women against protein data from another cannot separate a biological mechanism from a platform difference.

That limitation points directly at the experiment that would settle the question. Transcript and protein need to be measured in the same specimens, from the same women, with the transcript region harmonised against the probes and reads used in public datasets and the protein assay calibrated against a standard. Measured alongside those, VDR half-life would test rather than assume the mechanism we consider most likely: that VDR protein turns over more rapidly in leiomyoma than in myometrium, which would lower protein abundance while leaving transcription unchanged. Because VDR stability is modulated by its ligand, this hypothesis is biologically plausible and pharmacologically tractable, and it makes a prediction that a single well-designed study can falsify.

Two practical consequences follow for work in this area. First, VDR transcript abundance should not be used as a surrogate for VDR protein or for vitamin D responsiveness in fibroid tissue until the two are shown to move together there; the present analysis suggests they do not. Second, the finding should not be read as evidence for or against vitamin D supplementation in leiomyoma, since the direction of the receptor’s abundance at the protein level, which is what determines signalling capacity, remains the more likely determinant of any therapeutic response, and it has not been measured here.

The wider lesson concerns the reuse of public expression data. A pooled reanalysis of this kind can answer a question about transcript abundance robustly and at a scale no single study could achieve, and it did so here. It cannot, on its own, speak to protein. The value of such an analysis lies as much in the precision with which it defines what remains unknown as in the estimate it produces.

